# Computational insights into the interaction of TMCD and a related oligomer with estrogen receptor alpha (ER*α*)

**DOI:** 10.64898/2026.12.14.773862

**Authors:** Andrea Levy, Josep Esteban Montes, Ursula Rothlisberger

## Abstract

In recent years, the demand for safe plastic products is constantly growing, as researchers and regulatory agencies examine the chemicals that can leach from everyday products and threaten consumer health. For example, Bisphenol A (BPA), a widely used industrial chemical, is known to be an endocrine-disrupting agent, and this has motivated the development of “BPA-free” alternatives. One of them is Eastman’s Tritan™ copolyester, whose monomers have been reported to lack estrogenic activity. However, it remains unclear whether this reflects an intrinsic inability to bind to hormone receptors or a failure to activate them. In addition, short oligomers that can leach from the copolyester raise additional potential safety concerns. In this work, we use microsecond-scale molecular dynamics simulations and MM/PB(GB)SA free energy calculations to study how a Tritan™ monomer (TMCD) and a short oligomer (DMT–TMCD) interact with the ligand-binding domain of estrogen receptor alpha (ERα) in comparison with estradiol (E2) and BPA as references. Both TMCD compounds remain stably bound but adopt distinct binding modes: TMCD monomer is small and mobile, interacting mainly through water-mediated contacts with the binding pocket, whereas DMT–TMCD forms a direct hydrogen-bond network similar to that of other known ligands and has binding free energy estimates comparable to those of E2 and BPA. Our results suggest that the reported lack of estrogenic activity of TMCD should not be attributed to an inability to bind ERα, and, most importantly, that oligomers should be included in the hazard assessment of BPA alternatives.

## 1 Introduction

Bisphenol A (BPA) is an industrial chemical widely employed in the synthesis of polycarbonate plastics, epoxy resins, and vinyl ester resins.^1^ Its usage as a co-monomer confers favorable material properties, including mechanical robustness, thermal and chemical stability, and optical clarity. Nevertheless, BPA is subject to potential leaching into the environment, posing significant ecological and human health risks due to its ability to mimic natural sex hormones, i.e., estrogen and testosterone, and act as an endocrine-disrupting chemical (EDC).^2–5^ In response, numerous regulatory agencies have restricted or banned BPA in various consumer products,^6^ driving substantial research into the development of safe, ‘BPA-free’ alternatives.^7,8^ However, many proposed substitutes, such as Bisphenol S (BPS) and Bisphenol AF (BPAF), have proven to be regrettable substitutions, exhibiting health concerns, including endocrine-disrupting activity, comparable to that of BPA itself. ^9–11^

For a chemical to be considered an EDC, several conditions must be met. First, it must bind with sufficient affinity to a hormone receptor. Once bound, the molecule can disrupt the normal hormone signaling through two distinct mechanisms. Agonists mimic the natural hormone and activate the receptor: the ligand–receptor complex is transported to the cell nucleus, where it induces the transcription of specific proteins as if the endogenous ligand were bound. Antagonists, by contrast, bind the receptor without activating it, preventing the natural hormone from binding and mediating its effects, either through competitive binding or by stabilizing the receptor in an inactive conformation. Among hormone receptors, estrogen receptor alpha (ERα) is of particular relevance, as it regulates the expression of genes involved in cellular growth, metabolism, and reproduction, and is activated by the estrogen hormones.^12,13^

2,2,4,4-tetramethyl-1,3-cyclobutanediol (TMCD, also known as CBDO) is a monomer employed in the synthesis of polymeric materials with high thermal and mechanical stability, most notably in the production of Eastman’s Tritan™ copolyester. Current evidence does not indicate androgenicity and estrogenicity activity for the three monomers used in Eastman’s Tritan™ copolyester,^14^ and TMCD itself has been suggested to pose a low hazard potential.^15,16^ However, studies on this compound remain limited, and some findings have been criticized for insufficient in vivo protocols and data scarcity, as they only investigated the pure monomers,^17,18^ while other recent studies found evidence for Eastman’s Tritan™ copolyester and its monomers to interfere with gene expression and alter mammary epithelial cell metabolism,^19^ as well as with the phenotype and function of neutrophils, inflammatory cells that express hormone receptors. ^20^ Furthermore, it remains unclear whether the reported absence of hormonal activity for the monomers is caused by an inability to bind to hormone receptors or by different mechanisms, a distinction with significant implications for EDCs.

In this work, we employ computational techniques to investigate the interaction of TMCD and ERα in comparison to BPA, as well as estradiol (E2), one of the three major endogenous estrogens. Through this comparison, we aim to elucidate the molecular basis of the reported non-activity of TMCD and contribute to a more rigorous hazard assessment of this potential BPA alternative. To date, the only computational study addressing the activity of Tritan™ monomers employed molecular docking and binary QSAR models,^14^ concluding that none of the monomers investigated showed appreciable binding affinity for ERα, as well as estrogen receptor beta and androgen receptor. However, as docking alone provides limited mechanistic insight, the present work aims to offer a more detailed characterization of the binding landscape. Furthermore, we extend our analysis to one of the short oligomers identified by Kubicova et al. ^21^ as a potential migrant leaching from Eastman’s Tritan™ copolyester, for which, to the best of our knowledge, no prior computational study of the binding mode in complex with ERα has been reported.

The remainder of this paper is organized as follows. The computational methods employed are described in Section 2. Results characterize the binding of the different ligands to ERα where E2 and BPA are used as reference systems, and are compared with TMCD and the DMT–TMCD oligomer. In each case, binding is assessed through molecular dynamics (MD) simulations and end-point free energy calculations using MM/PBSA (Molecular Mechanics/Poisson–Boltzmann Surface Area) and MM/GBSA (Molecular Mechanics/Generalized Born Surface Area). Section 4 summarizes the main findings and their implications for the hazard assessment of TMCD-based materials.

## 2 Methods

### 2.1 System setup and equilibration

For all the molecules investigated in complex with ERα, we performed classical MD simulations with GROMACS^22^ (Version 2024.1), following a similar protocol. We started from the crystal structure (PDB ID 1GWR^23,24^) of the ligand-binding domain of human ERα (Figure 1) in complex with its natural ligand (E2), and equilibrated the solvated system to reach physiological conditions following standard procedures for classical MD (energy minimization, followed by simulations in the NVT and NPT ensembles).^25^ In particular, the system has been protonated using the H++ web server^26–28^ at pH 7.2 and salinity 0.15 M, and solvated with Na^+^/Cl^-^ counterions to reproduce the same salinity and ensure neutrality of the simulation box. The topology of the system has been prepared with AmberTools,^29^ using the ff14SB forcefield^30^ for the protein, the TIP3P^31^ rigid water model, in combination with compatible parameters for the ions. ^32,33^ The molecules have been described with the GAFF2 force field^34^ for the molecules, with RESP-fitted point charges obtained from ESP calculations with Gaussian (Version 16, Revision A.03^35^), with the recommended choice of the HF/6-31G* level of theory.

**Figure 1:**
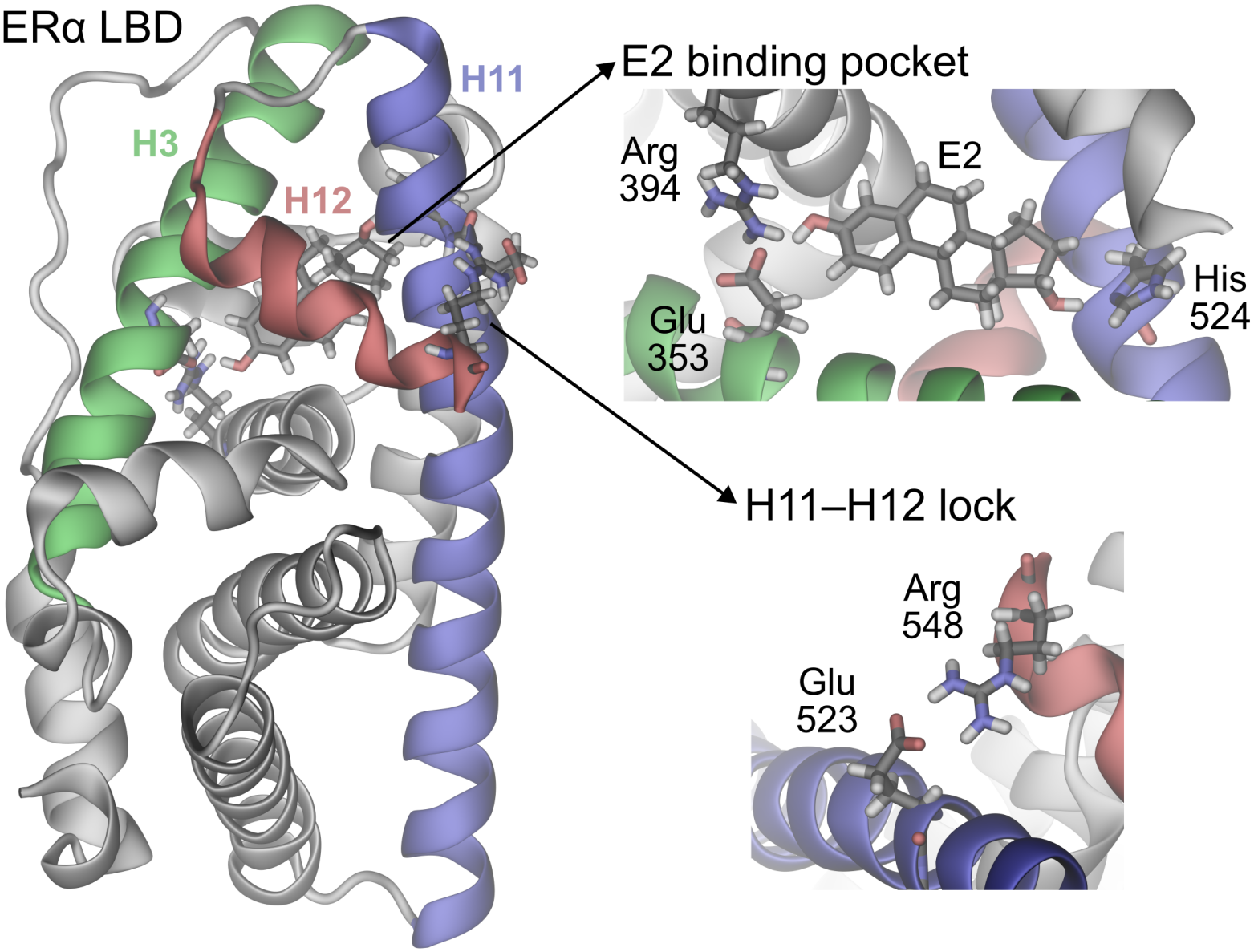
Structure of the ERα ligand-binding domain in complex with E2 (PDB ID 1GWR). Key helices involved in the activation are highlighted: H3 (green), H11 (blue), and H12 (red). Insets: E2 binding pocket, representing key residues for E2 binding (Arg394, Glu353, and His524), and H11–H12 ionic lock between Glu523 and Arg548.

Except for E2, which is already present in the crystal structure, the binding poses of all other ligands were predicted using the Boltz-2^36^ co-folding predictor and placed into the MD-equilibrated protein structure. Each system was then further equilibrated in two stages: first, a 1 ns MD run with positional restraints applied to the ligand, allowing the surrounding protein amino acids and solvent molecules to relax around the newly placed ligand. Then, an unrestrained 100 ns equilibration was performed to allow the relaxation of the full system. From this configuration, MD simulations of approximately 2.4 μs (two replicas per ligand with different initial velocities) have been performed for each ligand in the NVT ensemble, and the last 2 μs have been used for the analysis. We used a timestep of 2 fs (bonds between hydrogen and heavy atoms constrained with the LINCS constraint algorithm^37^), applying two thermostats on the solute (protein and ligand) and solvent (water and counterions) of the V-rescale type^38^ (Berendsen velocity rescaling with a stochastic term to ensure proper canonical ensemble sampling). Periodic boundary conditions are applied in all directions, with long-range electrostatics handled by the fast smooth Particle Mesh Ewald approach, ^39,40^ with a short-range electrostatic cutoff of 1.2 nm, while van der Waals interactions use a plain cut-off of 1.2 nm with a smooth switch from 1.0 nm (force switch option in GROMACS).

Trajectories have been analysed with GROMACS analysis tools, as well as with VMD software,^41^ while MM/PB(GB)SA analysis has been performed with the MMPBSA.py program^42^ (v.14.0) released with the open source AmberTools package.^29^ In particular, MM/PB(GB)SA analysis has been performed using a single-trajectory approach, in which receptor and ligand ensembles were extracted from one MD trajectory of the solvated complex (one frame every 300 ps extracted from the last 2 μs of the MD production, for a total of 6666 frames). For MM/GBSA, the polar solvation term was computed with the generalized Born model developed by A. Onufriev, D. Bashford, and D. A. Case^43^ (GB-OBC1, by setting igb=2), and the Generalized Born nonpolar term (ESURF) was calculated using Linear Combination of Pairwise Overlaps (LCPO) surface areas. For MM/PBSA, the Poisson-Boltzmann equation was solved with the internal PBSA solver of mmpbsa_py_energy, with the total non-polar solvation free energy modeled as a single term linearly proportional to the solvent accessible surface area^44^ (by setting inp=1).

### 2.2 Ligands selected

The initial structures of the four ligands selected have been either obtained from the PDB and protonated with Avogadro^45^ or directly prepared with the latter program. Figure 2 shows the four ligands selected for this study: estradiol (E2), bisphenol A (BPA), trans-2,2,4,4-tetramethyl-1,3-cyclobutanediol (TMCD), and one of the short oligomers identified by Kubicova et al.,^21^ composed of TMCD and dimethyl terephthalate (DMT). Notably, Kubicova et al. ^21^ reported different linear and cyclic oligomers, and the DMT–TMCD oligomer investigated in this study is the shortest *LTX* _2_-type of molecule that they reported, where they introduced a nomenclature for the oligomers in which the first letter describes the oligoemr type (L=linear), T indicates the terephthalic acid unitn and X indicates either TMCD or cyclohexanedimethanol (CHDM), the other monomers composing Eastman’s Tritan™ copolyester. As it was not possible to distinguish between the two diols by molecular mass,^21^ LTX_2_ can indicate either DMT–TMCD or DMT–CHDM, but we only investigated the former in this study.

**Figure 2:**
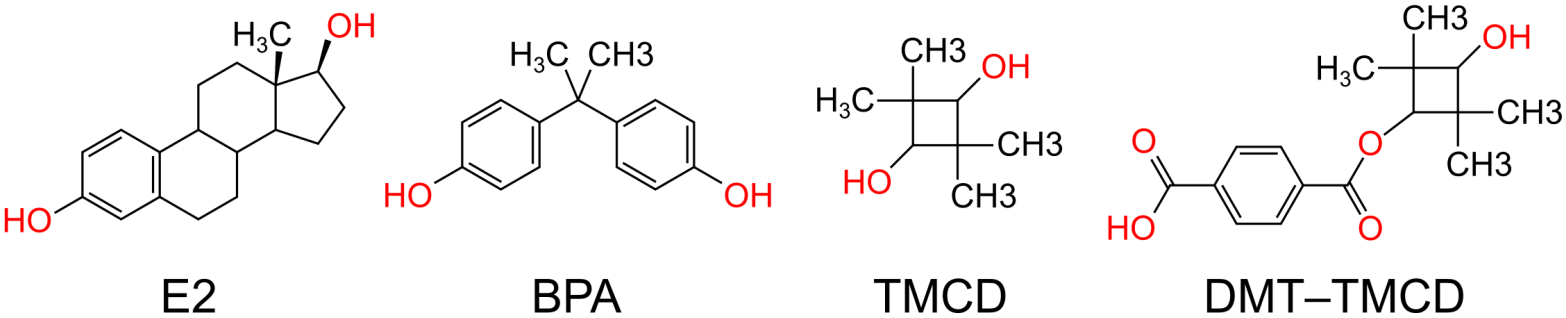
Chemical structure of the four ligands investigated in complex with ERα: estradiol (E2), bisphenol A (BPA), trans-2,2,4,4-tetramethyl-1,3-cyclobutanediol (TMCD), and 4-(3-hydroxy-2,2,4,4-tetramethylcyclobutyl)oxycarbonylbenzoic acid (DMT–TMCD). Chemical structures were generated using MolDraw.^46^

## 3 Results and Discussion

### 3.1 Molecular dynamics simulations

For all the ligands investigated, we placed the ligand in the binding pocket using Boltz-2. ^36^ Notably, without applying any constraint to the prediction, each ligand has been placed in the binding pocket of ERα as its natural ligand, i.e., E2. The ligand has then been placed into the MD-equilibrated structure, and each ligand–ERα system has been further slowly equilibrated. The analysis presented in this section originates from the last 2 μs of the MD production run for each ligand. Unless otherwise specified, reported values are calculated from the two independent replicas. Values are reported as mean *±* SD (SEM), where the mean is the mean of the two replica means, SD quantifies the within-replica fluctuations and is obtained by propagating the standard deviations calculated independently for each replica, and SEM quantifies the variability of the two replica means and is calculated as the standard deviation of the replica means divided by the square root of the number of replicas. Given the small number of independent replicas, SEM values should not be interpreted as a precise confidence interval. Per-replica means and standard deviations are given in the Supporting Information (SI).

Within this timescale, none of the ligands leave the binding pocket. This suggests that TMCD and DMT–TMCD, similarly to the known binders E2 and BPA, can be accommodated in the ERα ligand-binding domain within the microsecond timescale. To characterise the dynamics, we computed the root mean square displacement (RMSD) of the ligand heavy atoms (not hydrogen atoms) using two alignments: aligning on the protein backbone quantifies the ligand mobility in the pocket (RMSD_ligand_), while aligning on the ligand atoms themselves isolates its internal flexibility (RMSD_internal_). In both cases, the first configuration of the last 2 μs of MD simulation was used as reference. E2 is the most rigid ligand, with RMSD_ligand_ of 1.2*±*0.2(0.1)Å, and low RMSD_internal_ (0.21*±*0.04(0.02)Å), consistent with a stable binding mode and little internal mobility. BPA presents increased mobility, reflected in both quantities (2.1*±*0.3(0.004)Å and 1.2*±*0.2(0.1)Å, respectively). This is likely due to its different chemical structure with respect to E2, with BPA being more compact and spherical, allowing it to move more within the pocket, together with the presence of two symmetric phenol rings, which can rotate, increasing the internal mobility. The two additional ligands present distinct behaviors in the pocket. TMCD presents the largest RMSD_ligand_ (2.8*±*0.5(0.1)Å), while its RMSD_internal_ remains low (0.4*±*0.2(0.03)Å): its small rigid scaffold has limited internal degrees of freedom, but it can reorient and rotate within the pocket. Conversely, DMT–TMCD is larger and potentially flexible, and it presents RMSD_ligand_ comparable to that of E2 for one of the replicas (1.3*±*0.4Å), and a larger value for the other replica (2.8*±*0.5Å). Similar differences are also observable in RMSD_internal_. The larger values for the second replica are due to an increased mobility of the TMCD part of the DMT–TMCD oligomer, while DMT maintains similar RMSD values as in the first replica (additional details in Table S1).

To further characterize the interactions of the ligands in the pocket, we analysed the hydrogen bond network formed by each ligand with protein residues and water molecules (Tables 1 and S2). In addition, Figure 3 shows a two-dimensional interaction diagram obtained with PoseEdit,^47^ which illustrates the direct interactions of each ligand with the surrounding residues. Since each diagram is based on a single conformation, whereas the hydrogen bond network is dynamic, we selected for each ligand a representative frame that displays the most frequently observed hydrogen bonds along the MD trajectory. In case the conformations explored in the two replicas presented different hydrogen bond networks (Table S2), we considered the one that corresponded to a lower free energy (investigated in the next section). TMCD forms few direct hydrogen bonds with the protein (0.3*±*03(0.005)), and the two hydroxyl groups in its structure mainly form hydrogen bonds with water molecules (1.7*±*0.6(0.002)), which bridge the ligand to the surrounding residues (Figure 3). On the other hand, DMT–TMCD forms a stable hydrogen bond network with the protein (0.9*±*04(0.08)), sharing similarities with both E2 and BPA: it interacts significantly with His524 (occupancy 80.5% and 32.3% in the two replicas, respectively) and Glu353 (occupancy 19.5% and 38.5% in the two replicas, respectively).

**Figure 3:**
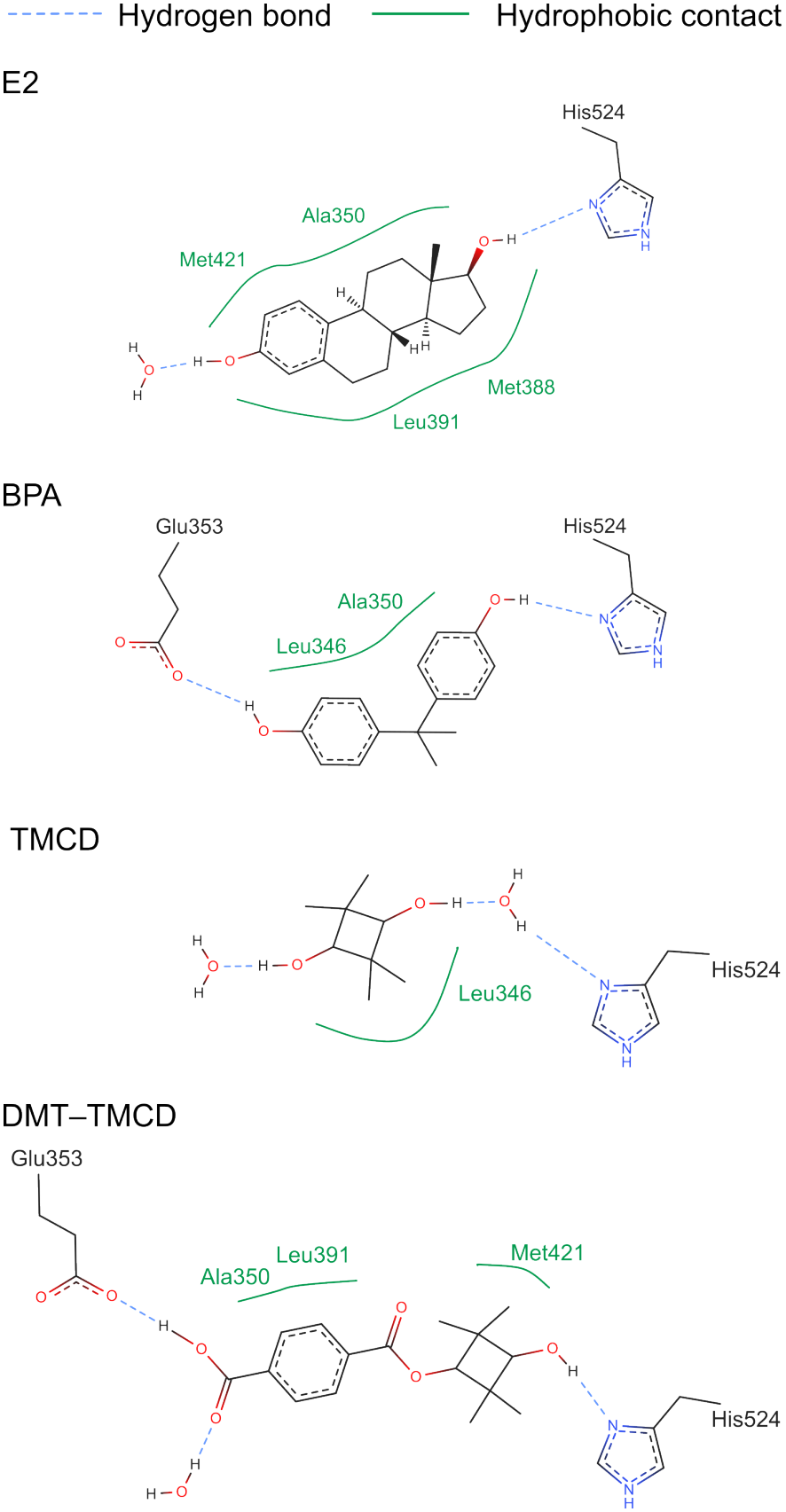
Two-dimensional interaction diagram illustrating the direct interactions of each ligand with the surrounding residues. Generated using PoseEdit.^47^

Together, these results suggest distinct interaction mechanisms. TMCD is small and mobile in the pocket, and its interaction with ERα is mainly water-mediated, in proximity to His524. This could explain why molecular docking and binary QSAR studies, which typically neglect explicit water, found no appreciable binding affinity for the TMCD monomer.^14^ DMT–TMCD, in contrast, fits the pocket more effectively and reproduces key hydrogen bonds of known ligands, compatible with a more stable binding.

**Table 1:** Average number of hydrogen bonds formed by each ligand with water molecules and with protein residues, and frequency of the hydrogen bonds with the key residues, over the last 2 *µ*s of each replica. Number of hydrogen bonds are reported as mean *±* SD (SEM), while frequencies as mean *±* (SEM).

|  | Number of hydrogen bonds |  | Frequency (%) |  |  |  |
| Ligand | ligand–water | ligand–protein | His524 | Glu353 | Leu346 | Thr347 |
|---|---|---|---|---|---|---|
| E2 | 1.5 ± 0.5 (0.1) | 0.9 ± 0.3 (0.04) | 84.7 (1.8) | 1.8 (1.7) | 0.0 (0.0) | 0.0 (0.0) |
| BPA | 0.9 ± 0.5 (0.4) | 1.1 ± 0.4 (0.3) | 33.9 (33.6) | 29.6 (18.1) | 3.7 (3.7) | 37.7 (28.8) |
| TMCD | 1.7 ± 0.6 (0.002) | 0.3 ± 0.3 (0.005) | 21.2 (0.9) | 0.0 (0.0) | 9.4 (0.5) | 0.0 (0.0) |
| DMT–TMCD | 1.4 ± 0.6 (0.007) | 0.9 ± 0.4 (0.08) | 56.4 (24.1) | 29.0 (9.5) | 0.0 (0.0) | 0.0 (0.0) |

### 3.2 Free energy estimates

Since pocket residence and hydrogen-bond patterns alone do not establish binding affinity, we used the same MD replicas to estimate the binding free energies of the different ligands via MM/PB(GB)SA calculations. Figure 4 reports the results of the analysis for each ligand (additional details in Table S3). It is important to note that this estimate does not include any entropy contribution; hence, the values should be used for relative comparisons between ligands rather than as absolute binding free energies.

**Figure 4:**
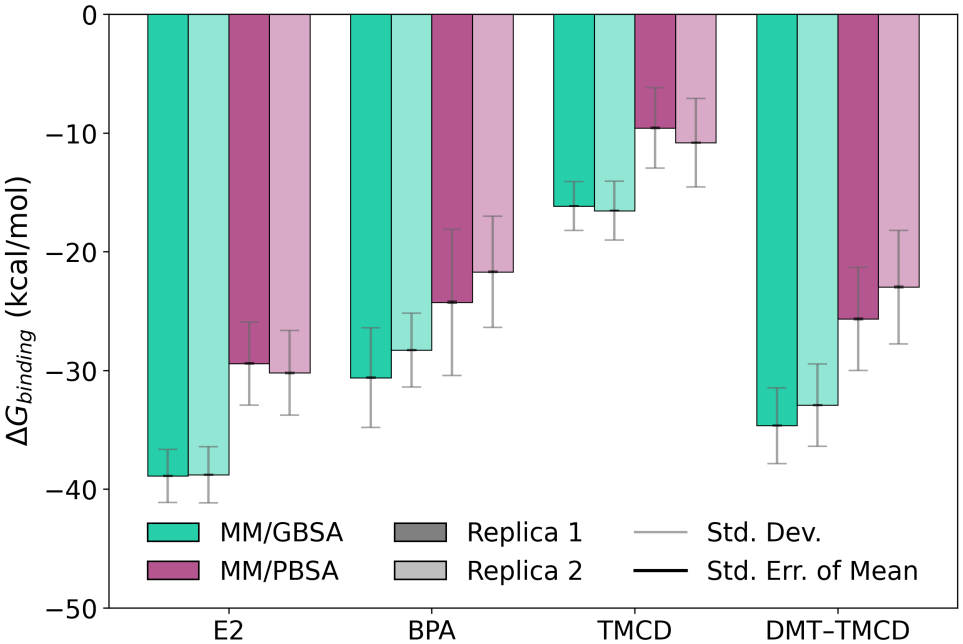
Free energy estimates for the different ligands with MM/GBSA (green) and MM/PBSA (purple). In this analysis, the ligand corresponded to the E2, BPA, TMCD, or DMT–TMCD molecule, while the receptor was the full ERα.

The natural ligand E2 shows the most favorable (negative) free energy of binding, while BPA presents a less favorable, but still significantly negative, free energy of binding, consistent with literature results, which indicate that BPA is a weaker binder than E2 to ERα. ^48,49^ DMT–TMCD presents less favorable free energies than E2, but similar to BPA, confirming that the low RMSD_ligand_ and stable hydrogen bond network observed are reflected by stable binding free energy.

Concerning the TMCD monomer, the free energy estimates are significantly less favorable than the other ligands. However, the values are still negative, confirming favorable binding. Notably, as observed from the MD simulations, the interaction of the ligand with the protein is mediated by water molecules. These are not included in the MM/PB(GB)SA analysis, hence the free energy value can be expected to be underestimated in magnitude. The same applies to other ligands which can have water-mediated interactions, but TMCD should present the larger effect due to its hydrogen bonding network.

The main reason for not including water molecules is practical: as waters exchange during the simulation, no single water can be consistently assigned to the receptor group along the analysis. Nevertheless, we identified subsets of the 2 μs simulations in which two given water molecules remained stable and mediated the TMCD–protein interaction for 3 ns, 6.6 ns, and 15 ns (10, 23, and 50 frames, respectively). MM/PB(GB)SA analysis for those frames (Table S4 shows that explicit waters can contribute up to -7.6 kcal/mol relative to the water-free MM/PBSA result on the full trajectory. However, these estimates are not entirely conclusive as they are derived from short subsets of the full simulation of variable length. Still, they suggest that the binding free energies of TMCD (and possibly other ligands) are underestimated, and that TMCD binds the pocket with a favorable free energy. The effect of including water-mediated contributions can significantly affect the estimate, and may also explain why previous docking studies on the monomer reported negligible binding affinity for TMCD.^14^

### 3.3 Activation mechanism

So far, the analysis focused on answering one fundamental question for assessing if a chemical can be considered an EDC: its binding to a hormone receptor with sufficient affinity. However, to be an EDC, the molecule has to disrupt hormone signaling either through an agonist or antagonist mechanism. The activation mechanism of ERα can proceed via two distinct pathways: ligand-independent activation function (AF-1) and ligand-dependent activation function (AF-2).^50,51^ AF-1 is mediated by the A/B domains of the N-terminal region in ERα, whereas AF-2 is mediated by the ligand-binding domain in the C-terminal region and constitutes the canonical ligand-dependent activation pathway. The molecular basis of AF-2 is the conformational transition of helix12 (H12), originally described as a “mouse trap model”:^52,53^ upon agonist binding, H12 assumes a closed conformation in which an ionic lock forms between H12 and H11, packing against H3 and H11 and trapping the ligand, while antagonists prevent H12 closure, causing it to occupy a groove formed by H5 and the carboxy-terminal end of H3 (Figure 1).^54,55^ More recent structural and biophysical studies have refined this view, suggesting the “dynamic stabilization model”, which suggests H12 is rather dynamic, stabilized by ligand binding.^56,57^ The activation process enables ERα homodimerization, followed by nuclear translocation and recruitment to gene promoters, along with the interaction with coactivator and corepressor factors that fine-tune gene expression.^58^

Given that our simulations were initiated from an activated receptor (PDB ID 1GWR,^23,24^ crystal structure of human ERα in complex with E2), and that the timescales and sampling requirements for a full H12 transition may not be reachable with classical MD simulations, the observation of a complete activation or deactivation process, involving large-scale repositioning of H12, is unlikely to be captured. Nonetheless, monitoring H12 behavior throughout the trajectory can provide relevant information that complements the binding analysis. In particular, we monitored the RMSD and RMSF of H12 relative to its initial position (agonist structure) to assess whether the closed conformation is maintained throughout the simulation. We also monitored the distance between Arg548 (H12) and Glu523 (H11), two key residues of the H11–H12 ionic lock, to evaluate whether this interaction remains intact.

In all simulations H12 remains in the vicinity of its initial position, i.e., the “mouse trap” conformation is not distrupted, but its mobility and the integrity of the H11–H12 lock vary among ligands and replicas (Figure 5). In the case of E2, H12 appears to be the most conserved in both replicas, with low RMSD and ionic lock distance around 2 Å and 5 Å, respectively. BPA shows larger lock distances in both replicas and, in one of them, larger RMSD. This is consistent with the proposed activation mechanism of BPA, a partial agonist that activates ER*α* but results in a more mobile H12 than in the presence of E2. ^59,60^ Notably, the lock can be lost without a large H12 displacement, as in the case of BPA, but the overall trend in Figure 5 indicates a correlation between the loss of the lock and an increased H12 mobility.

**Figure 5:**
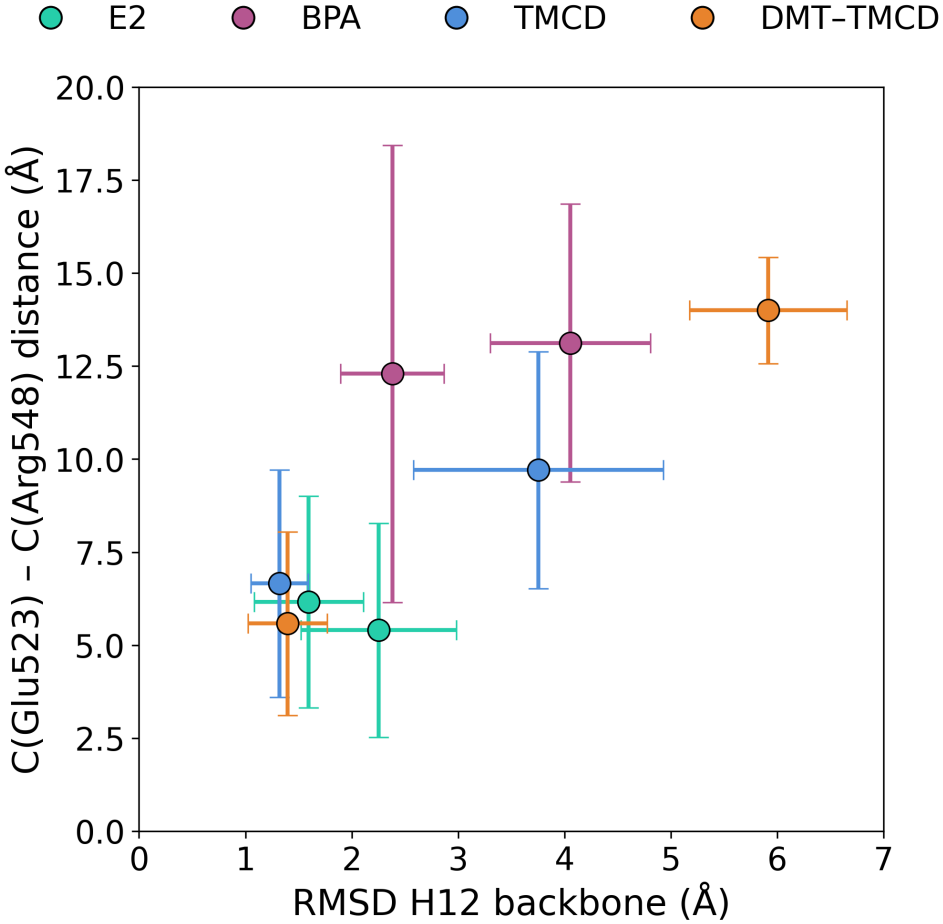
Ionic lock distance (C(Glu523)–C(Arg548)) versus H12 RMSD (backbone atoms) for E2, BPA, TMCD and DMT–TMCD. Each point is the mean of one replica, and error bars show the standard deviation of the distance (vertical) and RMSD (horizontal) over the trajectory.

For TMCD and DMT–TMCD, one replica shows values close to E2, suggesting stabilization of H12, while the other shows larger values. In TMCD, the second replica is intermediate between E2 and BPA, while in DMT–TMCD, it reaches an RMSD of approximately 6 Å, higher than BPA, with the lock fully lost.

Given the timescales accessed by the simulations and the limited number of replicas, these results cannot establish whether TMCD and DMT–TMCD are ERα agonists or antagonists. However, the possible stabilization of H12 and the H11–H12 ionic lock observed in one replica for each ligand does not fully exclude an agonist-like behavior for both TMCD and DMT–TMCD.

## 4 Conclusions

In this work, we investigated the interaction of TMCD, a monomer employed in the synthesis of Eastman’s Tritan™ copolyester, and DMT–TMCD, one of the potential migrants leaching from Eastman’s Tritan™ copolyester recently identified by Kubicova et al.,^21^ with ERα, using E2 and BPA, known ERα agonists, as reference. Using classical MD simulations and free energy calculations, we aimed to address two fundamental questions relevant to hazard evaluation: whether they bind to the receptor and whether binding could lead to receptor activation.

Within the timescale of our simulations (more than 2 μs), both compounds remain stably within the binding pocket of ERα’s ligand-binding domain, but with two distinct modes. TMCD is a small and compact ligand which appears to be highly mobile in the pocket, forming stable interactions with the protein mediated by water molecules. DMT–TMCD better fits the pocket and forms a stable hydrogen-bond network with His524 and Glu353, similar to the known ligands. This is reflected in binding free energy estimates, comparable to those of BPA for DMT–TMCD, and significantly lower for TMCD. The latter is not only due to the less stable hydrogen bond network formed by the TMCD monomer, but also to a systematic overestimation of the values when water molecules are not explicitly taken into account, which may explain why earlier docking and QSAR studies reported did not find appreciable binding affinity for the monomer. ^14^ Overall, our results suggest that the absence of estrogentic activity reported for TMCD should not be attributed to the inability to bind ER*α*, since TMCD seems to be able to bind, even if weakly. On the other hand, DMT–TMCD has the ideal size and location of hydrogen-bonding groups to fit the pocket, and binds with an affinity comparable to that of BPA. Concerning the activation mechanism, both TMCD and DMT–TMCD appear to have the ability to reduce the mobility of H12 and stabilize the H11–H12 ionic lock, with potential relevance for the activation mechanism. However, these observations alone do not allow us to classify TMCD and DMT–TMCD as agonists or antagonists, given timescales accessible with classical MD simulations. They do show, however, that an agonist-like behaviour cannot be excluded.

Even if not conclusive, this work contributes to the assessment of the potential estrogenic activity of BPA replacements, and shows that the hazard assessment of alternative plastic materials should consider not only their monomers, but also the oligomers that can migrate from the final product. Future computational work should investigate the activation mechanism in more detail and extend the analysis to other oligomers as well as to other hormone receptors, such as estrogen receptor beta and androgen receptor. In parallel, experimental validation would be needed to confirm these predictions. Overall, our results indicate that BPA alternatives deserve careful attention in hazard assessment, and that the absence of hormonal activity for the monomers does not itself guarantee the safety of the materials.

## Author Information

### Author Contributions

**Andrea Levy**: conceptualization (lead), methodology (lead), formal analysis (lead), investigation (equal), writing – original draft (lead), writing – review and editing (equal), visualization (lead), supervision (supporting). **Josep Esteban Montes**: conceptualization (supporting), methodology (supporting), formal analysis (supporting), investigation (equal), writing – original draft (supporting), writing – review and editing (equal). **Ursula Rothlisberger**: conceptualization (lead), writing – review and editing (equal), supervision (lead), funding acquisition (lead).

## Acknowledgments

The authors gratefully acknowledge Sophia K. Johnson and Salomé Guilbert for helpful scientific discussions during the initial stages of this project. J. E. M. gratefully acknowledges the Global Faculty UB programme for facilitating his research stay at EPFL. This work has been supported by the Swiss National Science Foundation (grants 200020-185092 and 200020-219440), and used computing time from the Swiss National Computing Centre CSCS.

## Data availability

The data generated for this work are publicly available on Zenodo under https://doi.org/10.5281/zenodo.25098205, including Jupyter Notebooks to reproduce the analysis and generate the plots presented.

## Supporting Information

**Table S1:** RMSD_ligand_ and RMSD_internal_ for each replica. Values are reported as mean *±* SD.

| Ligand | Replica | RMSD<sub>ligand</sub> (Å) | RMSD<sub>internal</sub> (Å) |
|---|---|---|---|
| E2 | Rep. 1 | 1.4±0.3 | 0.2±0.1 |
| E2 | Rep. 2 | 1.1±0.3 | 0.2±0.1 |
| BPA | Rep. 1 | 2.1±0.5 | 1.2±0.3 |
| BPA | Rep. 2 | 2.1±0.4 | 1.1±0.3 |
| TMCD | Rep. 1 | 2.8±0.7 | 0.4±0.3 |
| TMCD | Rep. 2 | 2.9±0.8 | 0.4±0.2 |
| DMT–TMCD | Rep. 1 | 1.3±0.4 | 0.5±0.3 |
| DMT–TMCD | Rep. 2 | 2.8±0.5 | 1.2±0.2 |
| DMT monomer in DMT–TMCD | Rep. 1 | 1.4±0.4 | – |
| DMT monomer in DMT–TMCD | Rep. 2 | 2.0±0.3 | – |
| TMCD monomer in DMT–TMCD | Rep. 1 | 1.3±0.5 | – |
| TMCD monomer in DMT–TMCD | Rep. 2 | 3.4±0.7 | – |

**Table S2:**
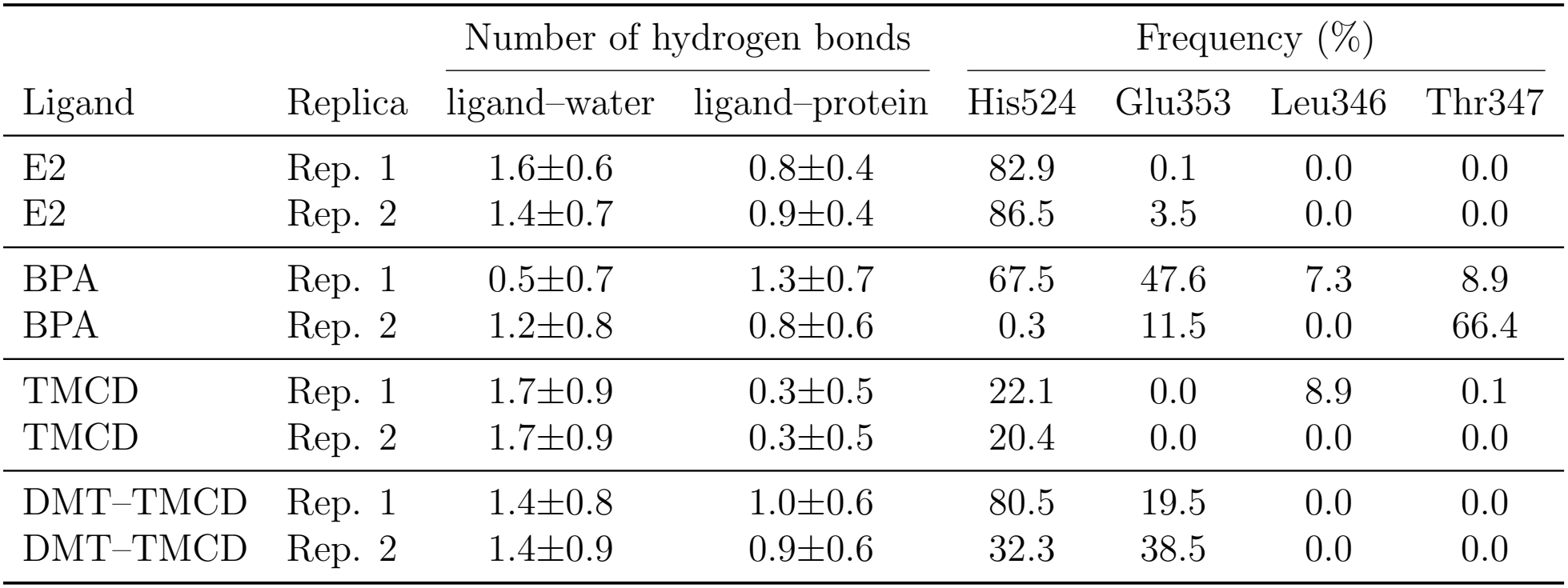
Number of hydrogen bonds formed and frequency of hydrogen bonds with the key residues for each replica. The number of hydrogen bonds is reported as mean *±* SD, while frequencies are reported as percentages.

|  |  | Number of hydrogen bonds |  | Frequency (%) |  |  |  |
| Ligand | Replica | ligand–water | ligand–protein | His524 | Glu353 | Leu346 | Thr347 |
|---|---|---|---|---|---|---|---|
| E2 | Rep. 1 | 1.6±0.6 | 0.8±0.4 | 82.9 | 0.1 | 0.0 | 0.0 |
| E2 | Rep. 2 | 1.4±0.7 | 0.9±0.4 | 86.5 | 3.5 | 0.0 | 0.0 |
| BPA | Rep. 1 | 0.5±0.7 | 1.3±0.7 | 67.5 | 47.6 | 7.3 | 8.9 |
| BPA | Rep. 2 | 1.2±0.8 | 0.8±0.6 | 0.3 | 11.5 | 0.0 | 66.4 |
| TMCD | Rep. 1 | 1.7±0.9 | 0.3±0.5 | 22.1 | 0.0 | 8.9 | 0.1 |
| TMCD | Rep. 2 | 1.7±0.9 | 0.3±0.5 | 20.4 | 0.0 | 0.0 | 0.0 |
| DMT–TMCD | Rep. 1 | 1.4±0.8 | 1.0±0.6 | 80.5 | 19.5 | 0.0 | 0.0 |
| DMT–TMCD | Rep. 2 | 1.4±0.9 | 0.9±0.6 | 32.3 | 38.5 | 0.0 | 0.0 |

**Table S3:** Free energy estimates via MM/PB(GB)SA analysis. Values are reported as mean *±* SD (SEM) and are all in kcal/mol.

| Ligand | Rep. | VDWAALS | EEL | EGB/<br>EPB | ESURF/<br>ENPOLAR | G (gas) | G (solv) | **TOTAL** |
|---|---|---|---|---|---|---|---|---|
| **MM/GBSA** |  |  |  |  |  |  |  |  |
| E2 | 1 | -42.8±2.2(0.03) | -8.8±2.2(0.03) | 18.0±1.7(0.02) | -5.3±0.2(0.002) | -51.6±2.7(0.03) | 12.7±1.7(0.02) | **-38.9±2.2(0.03)** |
| E2 | 2 | -42.4±2.3(0.03) | -9.5±3.3(0.04) | 18.5±2.3(0.03) | -5.3±0.1(0.002) | -52.0±3.6(0.04) | 13.2±2.3(0.03) | **-38.8±2.4(0.03)** |
| BPA | 1 | -32.9±2.7(0.03) | -20.6±6.4(0.08) | 27.8±3.4(0.04) | -4.9±0.2(0.002) | -53.5±6.7(0.08) | 22.9±3.3(0.04) | **-30.6±4.2(0.05)** |
| BPA | 2 | -33.5±2.3(0.03) | -11.4±6.3(0.08) | 21.5±4.2(0.05) | -4.9±0.2(0.002) | -44.9±6.2(0.08) | 16.7±4.2(0.05) | **-28.3±3.1(0.04)** |
| TMCD | 1 | -21.4±1.4(0.02) | -4.3±2.6(0.03) | 12.7±1.8(0.02) | -3.1±0.2(0.002) | -25.7±3.0(0.04) | 9.5±1.8(0.02) | **-16.2±2.0(0.03)** |
| TMCD | 2 | -21.1±1.6(0.02) | -5.1±3.4(0.04) | 12.8±2.2(0.03) | -3.1±0.2(0.002) | -26.2±3.8(0.07) | 9.7±2.1(0.03) | **-16.5±2.5(0.03)** |
| DMT–TMCD | 1 | -41.1±2.4(0.03) | -16.8±5.5(0.07) | 29.0±2.8(0.03) | -5.8±0.2(0.002) | -57.8±5.2(0.06) | 23.2±2.8(0.03) | **-34.7±3.2(0.04)** |
| DMT–TMCD | 2 | -39.4±2.6(0.03) | -17.2±5.9(0.07) | 29.4±3.4(0.04) | -5.7±0.2(0.003) | -56.6±5.7(0.07) | 23.7±3.4(0.04) | **-32.9±3.5(0.04)** |
| **MM/PBSA** |  |  |  |  |  |  |  |  |
| E2 | 1 | -42.8±2.2(0.03) | -8.8±2.2(0.03) | 25.8±3.3(0.04) | -3.6±0.1(0.001) | -51.6±2.7(0.03) | 22.2±3.3(0.04) | **-29.4±3.5(0.04)** |
| E2 | 2 | -42.4±2.3(0.03) | -9.5±3.3(0.05) | 25.3±3.6(0.04) | -3.6±0.08(0.001) | -52.0±3.6(0.04) | 21.7±3.6(0.04) | **-30.2±3.6(0.04)** |
| BPA | 1 | -32.9±2.7(0.03) | -20.6±6.4(0.08) | 32.4±4.2(0.05) | -3.2±0.1(0.001) | -53.5±6.8(0.08) | 29.2±4.2(0.05) | **-24.3±6.2(0.08)** |
| BPA | 2 | -33.5±2.3(0.03) | -11.4±6.3(0.08) | 26.5±5.2(0.06) | -3.3±0.1(0.001) | -44.9±6.2(0.08) | 23.2±5.2(0.06) | **-21.8±4.7(0.06)** |
| TMCD | 1 | -21.4±1.4(0.02) | -4.3±2.6(0.03) | 18.6±3.2(0.04) | -2.5±0.07(0.001) | -25.7±3.0(0.04) | 16.1±3.3(0.04) | **-9.6±3.4(0.04)** |
| TMCD | 2 | -21.1±1.6(0.02) | -5.1±3.4(0.04) | 17.9±3.3(0.04) | -2.5±0.08(0.001) | -26.2±3.8(0.05) | 15.4±3.3(0.04) | **-10.8±3.7(0.05)** |
| DMT–TMCD | 1 | -41.1±2.4(0.03) | -16.8±5.5(0.07) | 36.0±3.7(0.05) | -3.8±0.08(0.001) | -57.8±5.2(0.06) | 32.2±3.7(0.05) | **-25.7±4.4(0.05)** |
| DMT–TMCD | 2 | -39.4±2.6(0.03) | -17.2±5.9(0.07) | 37.6±4.9(0.06) | -3.9±0.1(0.001) | -56.6±5.7(0.07) | 33.7±4.9(0.06) | **-23.0±4.8(0.06)** |

**Table S4:**
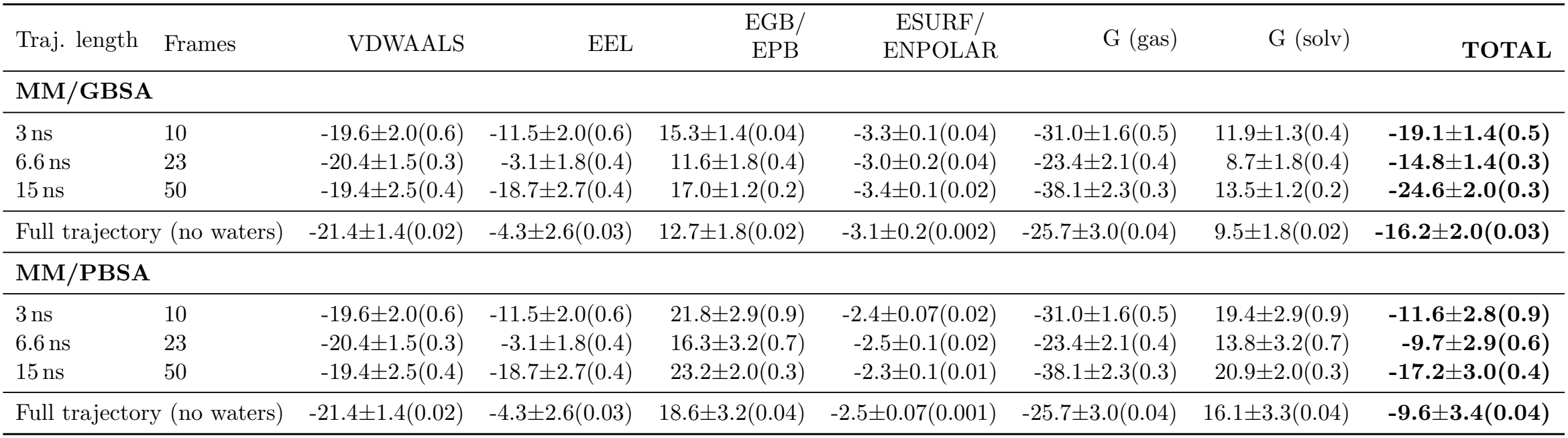
Free energy estimates via MM/PB(GB)SA analysis for TMCD, in which two water-coordinating water molecules have been included in the receptor group. For comparison, the same estimate is reported for the full trajectory, in which water molecules have not been included. Values are reported as mean *±* SD (SEM) and are all in kcal/mol.

**Table S5:** H12 backbone RMSD for each replica. Values are reported as mean *±* SD over the trajectory.

| Ligand | Replica | RMSD (Å) |
|---|---|---|
| E2 | Rep. 1 | 2.3±0.7 |
| E2 | Rep. 2 | 1.6±0.5 |
| BPA | Rep. 1 | 2.4±0.5 |
| BPA | Rep. 2 | 4.1±0.8 |
| TMCD | Rep. 1 | 1.3±0.3 |
| TMCD | Rep. 2 | 3.8±1.2 |
| DMT–TMCD | Rep. 1 | 1.4±0.4 |
| DMT–TMCD | Rep. 2 | 5.9±0.7 |

**Table S6:** Distance between C(Glu523) and C(Arg548), the residues forming the H11–H12 ionic lock, for each replica. Values are reported as mean *±* SD over the trajectory.

| Ligand | Replica | Distance (Å) |
|---|---|---|
| E2 | Rep. 1 | 5.4±2.9 |
| E2 | Rep. 2 | 6.2±2.8 |
| BPA | Rep. 1 | 12.3±6.1 |
| BPA | Rep. 2 | 13.1±3.7 |
| TMCD | Rep. 1 | 6.7±3.1 |
| TMCD | Rep. 2 | 9.7±3.2 |
| DMT–TMCD | Rep. 1 | 5.6±2.5 |
| DMT–TMCD | Rep. 2 | 14.0±1.4 |

## References

(1) Handbook of Engineering and Speciality Thermoplastics: Polyethers and Polyesters; Wiley, 2011; DOI: 10.1002/9781118104729.

(2) Konieczna, A.; Rutkowska, A.; Rachon, D. Health risk of exposure to Bisphenol A (BPA). Rocz. Panstw. Zakl. Hig. 2015, 66.

(3) Valentino, R.; D’Esposito, V.; Ariemma, F.; Cimmino, I.; Beguinot, F.; Formisano, P. Bisphenol A environmental exposure and the detrimental effects on human metabolic health: is it necessary to revise the risk assessment in vulnerable population? J. Endocrinol. Invest. 2016, 39, 259–263.

(4) Vom Saal, F. S.; Vandenberg, L. N. Update on the health effects of bisphenol A: overwhelming evidence of harm. Endocrinology 2021, 162, bqaa171.

(5) Janda, R.; Ukić, Š.; Mikulec, N.; Vitale, K. Bisphenol A–an environmental and human threat. Agric. Conspec. Sci. 2021, 86, 295–304.

(6) Kassotis, C. D.; Vandenberg, L. N.; Demeneix, B. A.; Porta, M.; Slama, R.; Trasande, L. Endocrine-disrupting chemicals: economic, regulatory, and policy implications. Lancet Diabetes Endocrinol. 2020, 8, 719–730.

(7) Nelson, A. M.; Long, T. E. A perspective on emerging polymer technologies for bisphenol-A replacement. Polym. Int. 2012, 61, 1485–1491.

(8) Ji, Z.; Liu, J.; Sakkiah, S.; Guo, W.; Hong, H. BPA Replacement Compounds: Current Status and Perspectives. ACS Sustainable Chem. Eng. 2021, 9, 2433–2446.

(9) Bittner, G. D.; Yang, C. Z.; Stoner, M. A. Estrogenic chemicals often leach from BPA-free plastic products that are replacements for BPA-containing polycarbonate products. Environ. Health 2014, 13, 41.

(10) Eladak, S.; Grisin, T.; Moison, D.; Guerquin, M.-J.; N’Tumba-Byn, T.; Pozzi-Gaudin, S.; Benachi, A.; Livera, G.; Rouiller-Fabre, V.; Habert, R. A new chapter in the bisphenol A story: bisphenol S and bisphenol F are not safe alternatives to this compound. Fertil. Steril. 2015, 103, 11–21.

(11) Trasande, L. Exploring regrettable substitution: replacements for bisphenol A. Lancet Planet. Heath 2017, 1, e88–e89.

(12) Chen, P.; Li, B.; Ou-Yang, L. Role of estrogen receptors in health and disease. Front. Endocrinol. 2022, 13, 839005.

(13) Habara, M.; Shimada, M. Estrogen receptor *α* revised: Expression, structure, function, and stability. BioEssays 2022, 44, 2200148.

(14) Osimitz, T. G.; Eldridge, M. L.; Sloter, E.; Welsh, W.; Ai, N.; Sayler, G. S.; Menn, F.; Toole, C. Lack of androgenicity and estrogenicity of the three monomers used in Eastman’s Tritan™ copolyesters. Food Chem. Toxicol. 2012, 50, 2196–2205.

(15) Srebny, V.; Henneberger, L.; Koönig, M.; Huchthausen, J.; Braasch, J.; Escher, B. I. Beyond Estrogenicity: A Comparative Assessment of Bisphenol A and Its Alternatives in In Vitro Assays Questions Safety of Replacements. Environ. Sci. Technol. 2025, 59, 17457–17470.

(16) Srebny, V.; Braun, G.; Wojtysiak, N.; Escher, B. I. Introducing BPA-equivalents: assessing mixture toxicity and substitution of BPA in environmental exposure scenarios. Environ. Sci.: Process. Impacts 2026, 28, 779–792.

(17) Bittner, G.; Yaniger, S. Response to comment on “Lack of androgenicity and estrogenicity of the three monomers used in Eastman’s Tritan™ copolyesters” by Osimitz et al. (2012). Food Chem. Toxicol. 2012, 50, 4236–4238.

(18) Bittner, G. D.; Denison, M. S.; Yang, C. Z.; Stoner, M. A.; He, G. Chemicals having estrogenic activity can be released from some bisphenol a-free, hard and clear, thermoplastic resins. Environ. Health 2014, 13, 103.

(19) Lacouture, A.; Breton, Y.; Weidmann, C.; Goulet, S.-M.; Germain, L.; Pelletier, M.; Audet-Walsh, É. Estrogens and endocrine-disrupting chemicals differentially impact the bioenergetic fluxes of mammary epithelial cells in two-and three-dimensional models. Environ. Int. 2023, 179, 108132.

(20) Goulet, S.-M.; Chalifour, M.; Gignac, J.; Leblanc, P.-O.; Breton, Y.; Pelletier, M. Immunomodulatory effects of Tritan copolyester on human neutrophils. Environ. Res. 2026, 123966.

(21) Kubicova, M.; Eckardt, M.; Simat, T. J. Migration of oligomers from Tritan™ copolyester: application of hydrolysis for overall oligomer determination. Food Addit. Contam., Part A 2023, 40, 1074–1095.

(22) Abraham, M. J.; Murtola, T.; Schulz, R.; Páll, S.; Smith, J. C.; Hess, B.; Lindahl, E. GROMACS: High performance molecular simulations through multi-level parallelism from laptops to supercomputers. SoftwareX 2015, 1, 19–25.

(23) Brzozowski, A. M.; Pike, A. C. HUMAN OESTROGEN RECEPTOR ALPHA LIGAND-BINDING DOMAIN IN COMPLEX WITH 17BETA-OESTRADIOL AND TIF2 NRBOX3 PEPTIDE. 2002; 10.2210/pdb1gwr/pdb.

(24) Wärnmark, A.; Treuter, E.; Gustafsson, J.-Å.; Hubbard, R. E.; Brzozowski, A. M.; Pike, A. C. Interaction of transcriptional intermediary factor 2 nuclear receptor box peptides with the coactivator binding site of estrogen receptor α. J. Biol. Chem. 2002, 277, 21862–21868.

(25) Lemkul, J. A. Introductory Tutorials for Simulating Protein Dynamics with GROMACS. J. Phys. Chem. B 2024, 128, 9418–9435.

(26) Gordon, J. C.; Myers, J. B.; Folta, T.; Shoja, V.; Heath, L. S.; Onufriev, A. H++: a server for estimating pKas and adding missing hydrogens to macromolecules. Nucleic Acids Res. 2005, 33, W368–W371.

(27) Myers, J.; Grothaus, G.; Narayanan, S.; Onufriev, A. A simple clustering algorithm can be accurate enough for use in calculations of pKs in macromolecules. Proteins Struct. Funct. Bioinf. 2006, 63, 928–938.

(28) Anandakrishnan, R.; Aguilar, B.; Onufriev, A. V. H++ 3.0: automating pK prediction and the preparation of biomolecular structures for atomistic molecular modeling and simulation. Nucleic Acids Res. 2012, 40, W537–W541.

(29) Case, D. A.; Aktulga, H. M.; Belfon, K.; Cerutti, D. S.; Cisneros, G. A.; Cruzeiro, V. W. D.; Forouzesh, N.; Giese, T. J.; Götz, A. W.; Gohlke, H.; Izadi, S.; Kasavajhala, K.; Kaymak, M. C.; King, E.; Kurtzman, T.; Lee, T.-S.; Li, P.; Liu, J.; Luchko, T.; Luo, R.; Manathunga, M.; Machado, M. R.; Nguyen, H. M.; O’Hearn, K. A.; Onufriev, A. V.; Pan, F.; Pantano, S.; Qi, R.; Rahnamoun, A.; Risheh, A.; Schott-Verdugo, S.; Shajan, A.; Swails, J.; Wang, J.; Wei, H.; Wu, X.; Wu, Y.; Zhang, S.; Zhao, S.; Zhu, Q.; Cheatham, T. E. I.; Roe, D. R.; Roitberg, A.; Simmerling, C.; York, D. M.; Nagan, M. C.; Merz, K. M. J. AmberTools. J. Chem. Inf. Model. 2023, 63, 6183–6191.

(30) Maier, J. A.; Martinez, C.; Kasavajhala, K.; Wickstrom, L.; Hauser, K. E.; Simmerling, C. ff14SB: Improving the Accuracy of Protein Side Chain and Backbone Parameters from ff99SB. J. Chem. Theory Comput. 2015, 11, 3696–3713.

(31) Jorgensen, W. L.; Chandrasekhar, J.; Madura, J. D.; Impey, R. W.; Klein, M. L. Comparison of simple potential functions for simulating liquid water. J. Chem. Phys. 1983, 79, 926–935.

(32) Åqvist, J. Ion-Water Interaction Potentials Derived from Free Energy Perturbation Simulations. J. Phys. Chem. 1990, 94, 8021–8024.

(33) Smith, D. E.; Dang, L. X. Computer simulations of NaCl association in polarizable water. J. Chem. Phys. 1994, 100, 3757–3766.

(34) Wang, J.; Wolf, R. M.; Caldwell, J. W.; Kollman, P. A.; Case, D. A. Development and testing of a general amber force field. J. Comput. Chem. 2004, 25, 1157–1174.

(35) Frisch, M. J.; Trucks, G. W.; Schlegel, H. B.; Scuseria, G. E.; Robb, M. A.; Cheeseman, J. R.; Scalmani, G.; Barone, V.; Petersson, G. A.; Nakatsuji, H.; Li, X.; Caricato, M.; Marenich, A. V.; Bloino, J.; Janesko, B. G.; Gomperts, R.; Mennucci, B.; Hratchian, H. P.; Ortiz, J. V.; Izmaylov, A. F.; Sonnenberg, J. L.; Williams-Young, D.; Ding, F.; Lipparini, F.; Egidi, F.; Goings, J.; Peng, B.; Petrone, A.; Henderson, T.; Ranasinghe, D.; Zakrzewski, V. G.; Gao, J.; Rega, N.; Zheng, G.; Liang, W.; Hada, M.; Ehara, M.; Toyota, K.; Fukuda, R.; Hasegawa, J.; Ishida, M.; Nakajima, T.; Honda, Y.; Kitao, O.; Nakai, H.; Vreven, T.; Throssell, K.; Montgomery, J. A., Jr.; Peralta, J. E.; Ogliaro, F.; Bearpark, M. J.; Heyd, J. J.; Brothers, E. N.; Kudin, K. N.; Staroverov, V. N.; Keith, T. A.; Kobayashi, R.; Normand, J.; Raghavachari, K.; Rendell, A. P.; Burant, J. C.; Iyengar, S. S.; Tomasi, J.; Cossi, M.; Millam, J. M.; Klene, M.; Adamo, C.; Cammi, R.; Ochterski, J. W.; Martin, R. L.; Morokuma, K.; Farkas, O.; Foresman, J. B.; Fox, D. J. Gaussian 16 Revision A.03. 2016; Gaussian Inc. Wallingford CT.

(36) Passaro, S.; Corso, G.; Wohlwend, J.; Reveiz, M.; Thaler, S.; Somnath, V. R.; Getz, N.; Portnoi, T.; Roy, J.; Stark, H.; Kwabi-Addo, D.; Beaini, D.; Jaakkola, T.; Barzilay, R. Boltz-2: Towards Accurate and Efficient Binding Affinity Prediction. 2025; 10.1101/2025.06.14.659707, bioRxiv Preprint.

(37) Hess, B.; Bekker, H.; Berendsen, H. J.; Fraaije, J. G. LINCS: A linear constraint solver for molecular simulations. J. Comput. Chem. 1997, 18, 1463–1472.

(38) Bussi, G.; Donadio, D.; Parrinello, M. Canonical sampling through velocity rescaling. J. Chem. Phys. 2007, 126.

(39) Darden, T.; York, D.; Pedersen, L.; others Particle mesh Ewald: An N log (N) method for Ewald sums in large systems. J. Chem. Phys. 1993, 98, 10089–10092.

(40) Essmann, U.; Perera, L.; Berkowitz, M. L.; Darden, T.; Lee, H.; Pedersen, L. G. A smooth particle mesh Ewald method. J. Chem. Phys. 1995, 103, 8577–8593.

(41) Humphrey, W.; Dalke, A.; Schulten, K. VMD – Visual Molecular Dynamics. J. Mol. Graphics 1996, 14, 33–38.

(42) Miller III, B. R.; McGee Jr, T. D.; Swails, J. M.; Homeyer, N.; Gohlke, H.; Roitberg, A. E. MMPBSA. py: an efficient program for end-state free energy calculations. Journal of chemical theory and computation 2012, 8, 3314–3321.

(43) Onufriev, A.; Bashford, D.; Case, D. A. Exploring protein native states and large-scale conformational changes with a modified generalized born model. Proteins Struct. Funct. Bioinf. 2004, 55, 383–394.

(44) Tan, C.; Tan, Y.-H.; Luo, R. Implicit nonpolar solvent models. J. Phys. Chem. B 2007, 111, 12263–12274.

(45) Hanwell, M. D.; Curtis, D. E.; Lonie, D. C.; Vandermeersch, T.; Zurek, E.; Hutchison, G. R. Avogadro: an advanced semantic chemical editor, visualization, and analysis platform. J. Cheminf. 2012, 4, 17.

(46) Scidart Academy MolDraw – Free molecule drawing app and 3D viewer. https://www.moldraw.com/, Accessed October 2026.

(47) Diedrich, K.; Krause, B.; Berg, O.; Rarey, M. PoseEdit: enhanced ligand binding mode communication by interactive 2D diagrams. J. Comput.-Aided Mol. Des. 2023, 37, 491–503.

(48) Masuya, T.; Iwamoto, M.; Liu, X.; Matsushima, A. Discovery of novel oestrogen receptor *α* agonists and antagonists by screening a revisited privileged structure moiety for nuclear receptors. Sci. Rep. 2019, 9, 9954.

(49) Liu, X.; Shimohigashi, M.; Shimohigashi, Y. Bisphenol BPAF and BPC are agonists for estrogen receptor ER*α* but antagonists for N-terminal domain-lacking ER*α*. PLoS One 2026, 21, e0350499.

(50) Tora, L.; White, J.; Brou, C.; Tasset, D.; Webster, N.; Scheer, E.; Chambon, P. The human estrogen receptor has two independent nonacidic transcriptional activation functions. Cell 1989, 59, 477–487.

(51) Yaşar, P.; Ayaz, G.; User, S. D.; Güpür, G.; Muyan, M. Molecular mechanism of estrogen–estrogen receptor signaling. Reprod. Med. Biol. 2017, 16, 4–20.

(52) Wurtz, J.-M.; Bourguet, W.; Renaud, J.-P.; Vivat, V.; Chambon, P.; Moras, D.; Gronemeyer, H. A canonical structure for the ligand-binding domain of nuclear receptors. Nat. Struct. Biol. 1996, 3, 87–94.

(53) Stoica, A.; Katzenellenbogen, B. S.; Martin, M. B. Activation of estrogen receptor-*α* by the heavy metal cadmium. Mol. Endocrinol. 2000, 14, 545–553.

(54) Brzozowski, A. M.; Pike, A. C.; Dauter, Z.; Hubbard, R. E.; Bonn, T.; Engström, O.; Öhman, L.; Greene, G. L.; Gustafsson, J.-Å.; Carlquist, M. Molecular basis of agonism and antagonism in the oestrogen receptor. Nature 1997, 389, 753–758.

(55) Shiau, A. K.; Barstad, D.; Loria, P. M.; Cheng, L.; Kushner, P. J.; Agard, D. A.; Greene, G. L. The structural basis of estrogen receptor/coactivator recognition and the antagonism of this interaction by tamoxifen. Cell 1998, 95, 927–937.

(56) Kallenberger, B. C.; Love, J. D.; Chatterjee, V. K. K.; Schwabe, J. W. A dynamic mechanism of nuclear receptor activation and its perturbation in a human disease. Nat. Struct. Mol. Biol. 2003, 10, 136–140.

(57) Weikum, E. R.; Liu, X.; Ortlund, E. A. The nuclear receptor superfamily: A structural perspective. Protein Sci. 2018, 27, 1876–1892.

(58) Nishide, G.; Ishibashi, T.; Lim, K.; Qiu, Y.; Hazawa, M.; Matsushima, A.; Wong, R. W. Zooming into Gene Activation: Estrogen Receptor *α* Dimerization and DNA Binding Visualized by High-Speed Atomic Force Microscopy. ACS Nano 2025, 19, 15395.

(59) Delfosse, V.; Grimaldi, M.; Pons, J.-L.; Boulahtouf, A.; Le Maire, A.; Cavailles, V.; Labesse, G.; Bourguet, W.; Balaguer, P. Structural and mechanistic insights into bisphenols action provide guidelines for risk assessment and discovery of bisphenol A substitutes. Proc. Natl. Acad. Sci. U.S.A. 2012, 109, 14930–14935.

(60) Satpathy, R. Structural and dynamic characterization of estrogen receptor-*α* binding by bisphenol A and its analogues. Discov. Chem 2026, 3, 462.

